# Cooler air, not warmer oceans, predicts avian influenza dynamics in an urban seabird

**DOI:** 10.64898/2026.12.26.776844

**Authors:** Stephanie N. Hurd, Anne Schaefer, Wendy B. Puryear, Jonathan A. Runstadler, Mary Anne Bishop, Nichola J. Hill

## Abstract

Climate change is reshaping wildlife pathogens, yet predicting whether warming will aggravate or diminish transmission requires disentangling effects on the pathogen from effects on its hosts. For avian influenza viruses (AIv), warming is predicted to accelerate viral decay outside the host, but this overlooks how climate and urbanization alter host abundance and aggregation. We leveraged a rare 10-year natural experiment to test whether host dynamics, climatic conditions, or anthropogenic food subsidies best explain AIv prevalence in Glaucous-winged Gulls (*Larus glaucescens*) at Cordova, Alaska, where salmon-processing waste attracts dense gull aggregations. From 2011 to 2020, we monitored AIv in fecal samples. From 2016, we paired sampling with gull counts, age structure, air and sea surface temperatures lagged up to 14 days, and fish waste discharge. Prevalence peaked when mean air temperatures over the preceding ten days were around 10–12°C and when fewer gulls, but a higher proportion of juveniles, were present. Sea surface temperature and fish waste had no direct effect on prevalence but was associated with greater gull abundance. The 2014–2016 northeast Pacific marine heatwave did not alter annual prevalence. These results point to transmission on land, governed by short-term weather and the arrival of immunologically naive juveniles. In urbanized systems, human food subsidies that concentrate susceptible hosts on built structures may buffer influenza transmission against the losses in viral persistence predicted under climate warming.

## Introduction

Climate change is restructuring ecological systems across scales, from shifts in individual physiology and behavior to changes in species distributions and community composition (Lawler et al., 2013; Romano et al., 2023). Most of this evidence comes from macroscopic responses of plants and animals, yet climate change is simultaneously reshaping processes at the microbial scale, including pathogens of wildlife, with consequences that cascade back up to host populations and ecosystems. Despite this cross-scale relevance, the influence of climate on wildlife pathogens is rarely integrated into global change research or animal management (Altizer et al., 2013). Empirically measuring these effects in free-living animals is challenging requiring longitudinal sampling of the same animal population over decades to resolve the effect of climate fluctuations on pathogen dynamics. Moreover, predicting the effect of climate change on infectious disease requires disentangling complex host-pathogen interactions rather than a singular focus on the host or the pathogen in isolation. Resolving whether climate change is emerging as a major driver of pathogens, and whether these interactions will aggravate or diminish pathogen spread, is a critical question for predicting the consequences of a warming world.

Climate change does not affect all pathogens uniformly; responses are heterogenous and life-history dependent, reflecting the sheer taxonomic diversity of microbes and transmission modes (Mora et al., 2022). Vector-borne pathogens such as avian malaria (Garamszegi, 2011), West Nile, Dengue and Zika virus, are facilitated by warming temperatures that allow mosquitoes to overwinter and breed at higher latitudes. By contrast, air-borne pathogens such as SARS, seasonal human influenza, or pathogens with fecal-oral routes such as rotaviruses and norovirus (Chua et al., 2021) are projected to diminish as warming accelerates their decay in the external environment (Mora et al., 2022). For other host-pathogen systems, climate change has opposing effects on host and pathogen, such as the chytrid fungus of amphibians, *Batrachochytrium dendrobatidis* (*Bd*). Despite *Bd* growing best in culture at cooler temperatures, host immunity itself declines in response to warming, so that contrasting thermal effects on host and pathogen jointly drive *Bd*-associated amphibian declines (Raffel et al., 2013). Understanding the temperature sensitivity of the pathogen and host under real-world conditions, is critically important but is a level of mechanistic detail rarely captured by field studies.

Avian influenza viruses (AIv) are a compelling system for testing how climate change reshapes pathogen transmission in the wild. These rapidly evolving viruses are endemic in waterbirds, primarily the Anseriformes and Charadriiformes, circulating as low pathogenicity strains (LPAIv) that can evolve to highly pathogenicity (HPAIv) following adaptation in chickens, including the globally circulating strain of HPAIv H5N1 that has devastated wild birds and livestock populations. Transmission occurs when naive hosts are exposed to virions shed into water, land or air, a process governed by temperature and physio-chemical properties of the external environment (Stallknecht et al., 1990). As an RNA virus with a lipid envelope, degradation of the viral particle *in vitro* happens quickly in warm, humid, salty conditions leading to predictions that climate change will reduce viral persistence outside the host and narrow the window for transmission. This prediction, however, considers viral survival in isolation; it overlooks how climate change also alters the abundance, distribution, and movement of wild birds, ecological processes that strongly govern influenza transmission dynamics.

In parallel with climate change, urbanization is transforming natural habitats, often increasing the density of wildlife species that tolerate or thrive alongside humans (Schell et al., 2021). Gulls are a prominent, global example of wildlife that have adapted to urban environments due to their ecological plasticity (Belant, 1997; Taylor et al., 2024). Growing evidence suggests that urbanization can fundamentally reshape pathogen transmission by altering host abundance, aggregation, and movement (Teitelbaum et al., 2026). Under these conditions, the influence of climatic forcing on pathogen persistence may be diminished because dense host populations can sustain transmission through frequent direct contact, reducing reliance on environmental survival of the virus (Dalziel et al., 2018). Climate change and urbanization may therefore exert opposing pressures on influenza transmission: warming temperatures may shorten the persistence of virions outside the host, while urbanization or climate-driven redistribution of hosts may increase host aggregation sufficiently to sustain or even enhance transmission.

As human-dominated habitats expand, understanding how AIv infection responds to these overlapping stressors is increasingly urgent. It remains unclear to what extent observed infection patterns are driven by temperature-dependent viral processes versus host behavior and demography. Few systems provide the decades of coverage necessary to determine whether environmental change has measurably altered influenza dynamics *in situ.* Existing predictions of whether climate change will aggravate, diminish or have neutral effect on influenza transmission have relied on theoretical models parameterized from field and experimental studies (Brown & Rohani, 2012; Teitelbaum et al., 2025a) that consider a single temporal dimension of climate change - long-term climate warming. Resolving these competing mechanisms requires long-term study of viral persistence, host behavior and environmental conditions, capturing the influence of both extreme weather events and gradual climate warming.

High latitude regions like Alaska are particularly well-suited for investigating these questions as they are warming at some of the fastest rates on Earth. This study leverages a rare 10-year natural experiment to determine whether climate change is driving AIv prevalence in Alaska’s most abundant seabird, the Glaucous-winged Gull (*Larus glaucescens*). This species relies heavily on human-associated resources, including fisheries, landfills, and wastewater treatment plants (Hobson et al., 2015; Ahlstrom et al., 2021). We monitored AIv prevalence in a breeding colony near Cordova, Alaska from 2011 to 2020 and tested three potential drivers of prevalence: 1) host dynamics, including gull abundance and juvenile proportion, 2) climatic conditions, including sea surface and air temperatures and their long and short-term trends; and 3) anthropogenic food subsidies, quantified as fish waste generated by local salmon processing facilities. Our objective was to identify which of these mechanisms (or their combination) best explain decadal patterns in influenza prevalence, and thereby determine whether climate change is likely to aggravate, diminish, or have a neutral net effect on transmission. As global change causes these stressors to accumulate, it is essential to disentangle their effects to inform wildlife management and mitigate disease risk.

## Materials and Methods

### Study site

This study was conducted from April to September, 2011–2020, in Cordova, Alaska, where a large colony of Glaucous-winged Gulls (*Larus glaucescens*) returns each summer to breed (Figure 1a). Cordova is one of the largest commercial fishing ports in the United States, with 65.3 million pounds of seafood valued at US$76.4 million landed in 2022 (National Marine Fisheries Service, 2024). The study period coincides with the annual salmon fishery, during which Chinook, chum, coho, pink, and sockeye salmon are harvested (Alaska Department of Fish and Game (ADFG), 2024). After landing, salmon are processed locally, with high-value fillets retained for sale and the remaining carcasses processed for canning. This generates substantial quantities of fish-processing waste (offal, bones, and scales), which are discharged through outfall pipes into Cordova Harbor (Figure 1b), providing a predictable anthropogenic food subsidy for gulls.

**Figure 1.**
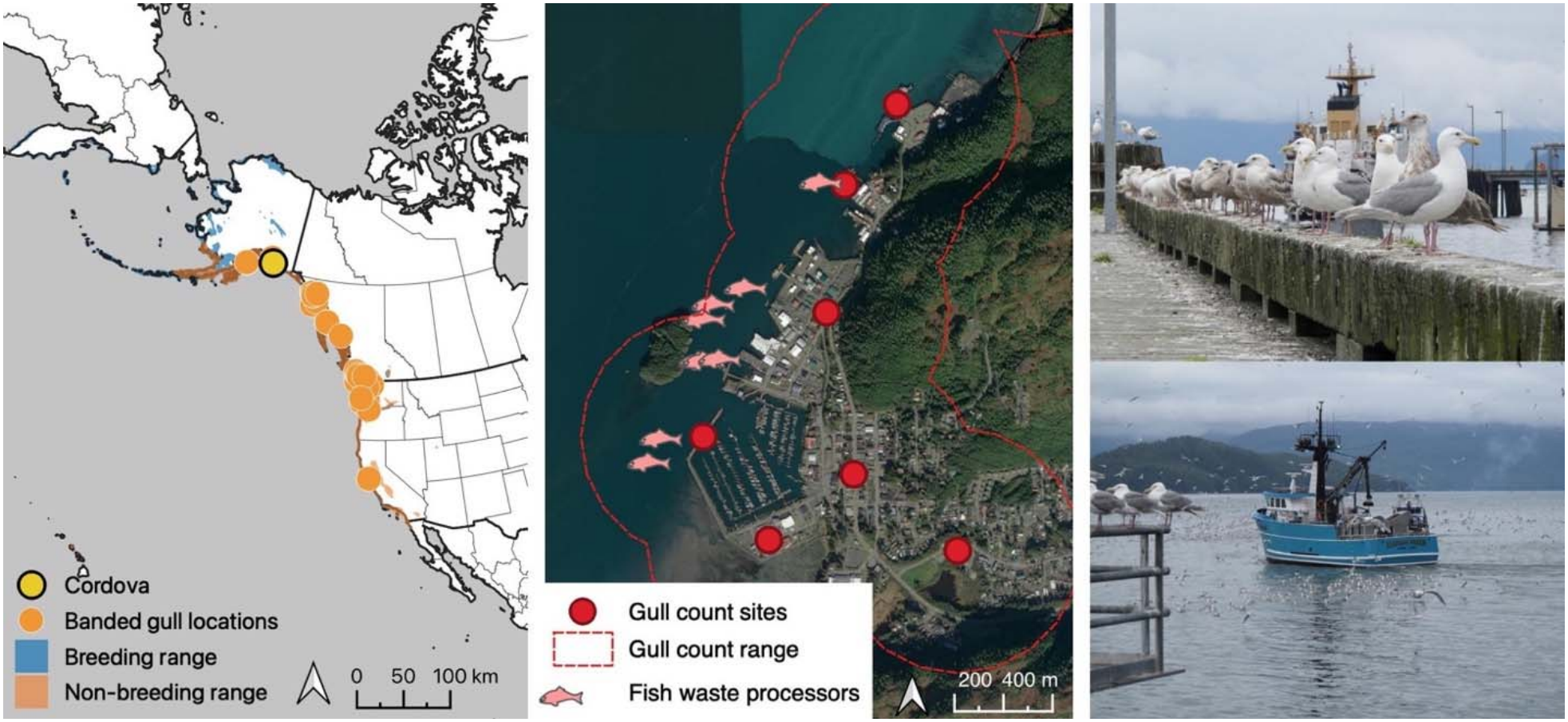
A) Location of the study site in Cordova, Alaska relative to the breeding and non-breeding range of Glaucous-Winged Gulls (eBird, 2023), and the locations of gulls banded during this study observed during the non-breeding season. B) Cordova Downtown showing the location of fish waste processor pipes and where gull counts were conducted. C) GWGUs exhibiting loafing behavior on a dock in Cordova Downtown. D) GWGUs foraging in a food resource pulse (i.e., fish waste) produced from offal discharged from processor pipes into the harbor and on a salmon fishing vessel.

The abundance of Glaucous-winged Gulls in Cordova reflects both the timing of fishing activity and the annual breeding cycle. Together, these processes produce movements between downtown Cordova and the nearby breeding colony on Egg Island (60.373607°N, 145.775312°W). During spring arrival (late April), gull abundance increases rapidly around the fish processors. Breeding adults subsequently disperse to Egg Island in early May to establish nests, before returning to Cordova from June, after chicks have either successfully fledged or failed to fledge. Gull abundance reaches a major peak during July and then declines as gulls depart for autumn migration (August–September) (Supplementary Figure S1). Previous surveillance at the Egg Island colony detected only low AIv prevalence, with three positive birds in 2012 (0.86%, *n* = 348), one in 2014 (0.76%, *n* = 132), and four in 2015 (1.40%, *n* = 285). These observations provided the rationale for evaluating whether processes operating within downtown Cordova better explain AIv prevalence.

During the fish processing season (June–September), facilities discharge offal, bones, and scales into Cordova Harbor through outfall pipes (Figure 1b). These discharges occur as discrete pulses that attract large aggregations of gulls (Figure 1c), which forage on floating fish waste by swimming and surface diving (Figure 1d). Between discharge events, gulls loaf in dense aggregations on nearby docks, pilings, and rooftops adjacent to the processing facilities (Figure 1c). Together, these behaviors create repeated opportunities for high host density and close contact on land.

Beginning in 2016, we quantified ecological variables hypothesized to influence AIv prevalence, including host demographic, climatic, and anthropogenic predictors. Because pathogen transmission and detection may lag environmental change, we evaluated both concurrent and time-lagged associations between predictor variables and AIv prevalence (Hall et al., 2020). This approach allows us to assess not only the magnitude and direction of relationships between these variables, but also the specific time periods prior to host sampling that are most influential for AIv detection.

### Host colony dynamics & AIv prevalence

#### Fecal sampling

Fecal samples from GWGU were collected and tested for the presence of AIv across 10 years from 2011 to 2020. Samples were collected in a linear transect along the ground where gulls congregate and therefore could not be attributed to specific individuals. To minimize the odds of duplicative sampling, collection of samples only occurred if they were more than 3 feet apart. Only fresh fecal samples that were wet rather than desiccated were collected to help ensure recovery of viral RNA. Sampling occurred between April and September each year, a 6-month period encompassing the arrival of spring migrants, breeding, and staging for autumn migration.

We tested fecal samples for AIv using the Omega Bio-tek viral RNA/DNA extraction (Norcross, GA) processed using the KingFisher Flex robot. Extracted RNA was tested for the presence of AIV using a one-step, reverse-transcription polymerase chain reaction (RT-PCR) targeting the conserved matrix gene (Spackman & Suarez, 2008). The RT-PCR was run on a QuantStudio 5 thermocycler (ThermoFisher, Waltham, MA) using the qScript XLT 1-Step RT-qPCR ToughMix Low-ROX (QuantaBio, Beverly, MA). Samples that generated a threshold cycle (Ct) value ≤ 45 were defined as positive (Hill et al., 2022) and further screened for the H5 high pathogenicity subtype using primers that target the hemagglutinin gene (Spackman et al., 2002). We quantified AIv prevalence as the total number of AIv-positive fecal samples over the total number of samples collected.

#### Presence of juveniles & host species diversity

During the collection of fecal samples, we conducted scan sampling after every 10 samples by recording the age and species of the five gulls in closest proximity to the fecal sample. We documented the presence and proportion of juveniles (i.e., first summer, hatch year birds) and adults (after hatch-year birds) in the group based on plumage and bill color (Hayward & Verbeek, 2020). To identify the species of each bird in nearby flocks, we used plumage and morphology to determine whether birds were GWGU, Herring Gull, Mew Gulls, or Black-legged Kittiwakes. We calculated ‘host species diversity’ as the number of different species present, GWGU included, prior to the sampling event to minimize disturbance to flocks.

#### Gull abundance

Glaucous-winged Gull abundance was surveyed approximately every two weeks from April through September, at sites throughout the Cordova area, from 2016 to 2020. Abundance was estimated using standardized point counts (Bishop et al., 2000). Two observers independently counted all gulls visible within a ∼500m range from a fixed observation point using a spotting scope. When total counts differed by more than 10%, the survey was immediately repeated by the two observers until agreement was achieved.

Survey locations were grouped into three regions based on their proximity to fish-processing facilities: Cordova Downtown, Cordova North, and Hartney Bay. Counts were conducted primarily during mid-tide conditions to minimize variation in gull distribution associated with tidal foraging opportunities. To evaluate whether tidal state influenced abundance estimates independently of fish-processing activity, we also tested for associations between gull counts and tidal cycle.

To link host abundance with AIv prevalence, each fecal sample was matched to the nearest abundance survey conducted within the same region and within three days of sample collection (Figure 1b). This was done because fecal sampling was conducted more frequently and across a broader spatial extent than abundance surveys, so many fecal samples did not have a contemporaneous gull count. Samples without a corresponding survey during this period were excluded from subsequent analyses.

#### Climatic variables

Sea surface temperature (SST) measured every six minutes was obtained from a sensor at the Ferry Dock in Cordova from the NOAA website (Station ID 9454050; 60° 33.5 N, 145° 45.3 W). We used these readings to calculate the mean, minimum, and maximum daily SST. Air temperatures measured every hour were obtained from the Cordova airport from the National Centers for Environmental Information website (Station WBAN:26410). We used these readings to calculate the mean, minimum, and maximum daily air temperatures.

#### Anthropogenic variables: subsidized fish waste

Fish waste from processors in and around Cordova represents a key food resource for GWGUs in Cordova. Commercial seafood processors are required to track and estimate the amount of fish waste discharged each season and report estimates to the Alaska Department of Environmental Conservation (DEC). Average daily fish waste discharged was calculated using these reported totals from 2016-2020. Most processors reported the totals monthly and this was converted to an average daily value by dividing by the number of processing days for that month.

#### Time lagging of predictor variables

We examined whether air temperature and SST from 1 to 14 days prior to sample collection influenced AIv prevalence. Using hourly air and SST data, we generated temperature variables with time lags ranging from 0 (day of sampling) to 14 days before sampling. For each lag time, we obtained the mean, minimum, and maximum daily temperatures for both air and sea surface. We also created aggregated temperature variables over three temporal windows: 0-7, 3-10, and 7-14 days prior to collection. Within each window, the mean, minimum, maximum, and standard deviation of hourly temperatures were obtained for both air and sea surface. We also created lagged variables of all other predictor variables from 0 to 14 days prior to sample collection, including: number of gulls, juvenile gull presence and proportion, presence and number of multiple species, and mean daily fish waste.

### Statistical analyses

#### Host, climatic, and anthropogenic drivers of AIv prevalence

To identify any host, climatic, and/or anthropogenic drivers of AIv prevalence, we tested whether these variables correlated with the AIv prevalence in fecal samples. Analyses were restricted to samples collected between 2016 and 2020 to align with the temporal coverage of other variables. During this period, we collected and tested a total of 6,034 fecal samples for AIv. From these, we included only those collected near the fish waste processors (i.e., Cordova Downtown) that also had complete data for other predictors, including the number of gulls within three days of sampling, juvenile presence and proportion, and number of species present (n = 1,428). As we collected multiple fecal samples at the same time and site, we aggregated data by day to avoid pseudoreplication and inflated Type I error. The response variable for all analyses was the daily AIv prevalence from fecal samples (n = 29). As this variable was right-skewed, we applied a square root transformation to improve normality.

To determine the relationship between host, anthropogenic, and climatic factors and AIv prevalence, we constructed separate models for each group of predictor variables as well as a final model that combined all predictor variables (Figure S2). We scaled all our predictor variables to aid in model convergence (Cheng et al., 2010). We first constructed global models in R version 4.4.1 (R Core Team, 2024) using a Generalized Additive Model (GAM), with restricted knots (k=3) to prevent overfitting, from the mgcv package (S. N. Wood, 2017), and then used the dredge function from the MuMIn package (Bartoń, 2025) to generate all possible model combinations of these predictor variables. Each global model was fit with a Gaussian distribution, which accommodates both linear and nonlinear relationships and is robust to mild deviations from normality.

To investigate the effect of host dynamics on AIv prevalence, we created a global model containing all host predictor variables. We did the same to create a second global model containing all anthropogenic predictor variables, and a third containing all climatic predictor variables (Figure S2). In each case, the response variable was the square root-transformation of AIv prevalence, and study year and collection month were included as random effects.

To determine the best performing models after dredging each global model, we excluded any with an ΔAkaike Information Criterion (ΔAICc) value greater than two. We then constructed a top model by including only the variables retained in the best performing models that fell within two ΔAICc. To avoid issues of multicollinearity, we revised the top model by removing any variables with high collinearity. If any Variance Inflation Factor (VIF) values provided by the car package (Fox & Weisberg, 2019) in R were >10, we visualized the correlation matrix using the corrplot package (Wei & Simko, 2021) and removed one predictor variable if their correlation coefficient was close to either positive or negative one. Then, we performed regression analysis of the top host model, top anthropogenic model, and top climate model to test for relationships between the predictor variables and AIv prevalence (Figure S2).

Finally, to compare the predictive power of each group of predictor variables (host, anthropogenic, and climatic), we constructed a final global model that included all the statistically significant variables from the top host, anthropogenic, and climatic models. Using the same method as before, we dredged this global model to select the top model containing predictor variables from all three groups and performed regression analysis. To assess which group of predictor variables best explains AIV prevalence, we also compared model performance between the four top models: (1) host-only model, (2) anthropogenic-only model, (3) climate-only model, and (4) combination model.

#### Indirect pathways linking climate, anthropogenic food subsidies, and host dynamics

To investigate the mechanisms underlying observed patterns in AIv prevalence, we examined relationships among predictor variables to identify potential indirect pathways linking climate and anthropogenic factors to host dynamics. Rather than modelling AIv prevalence as the response variable, these analyses treated host variables (gull abundance and juvenile proportion) as responses to determine whether climatic conditions and anthropogenic food subsidies influenced host population dynamics (Figure S3). Identifying correlations among predictor variables allowed us to evaluate whether environmental drivers could indirectly affect AIv prevalence through changes in host abundance or demographic structure.

These analyses were restricted to 2016–2020, when all predictor variables were available, and included only variables retained in the top-supported AIv prevalence models. Continuous predictors were centered and scaled to improve model convergence. To avoid confounding issues due to gull seasonal migration patterns (e.g., spring and fall migration, leaving for their breeding location on Egg Island), we temporally restricted our data to just when gulls congregate in Cordova, during the months of June and July (see Figure S1; n = 915).

To identify climatic influences on gull abundance we fitted linear mixed-effects models (lmer) using the *lme4* package (Bates et al., 2015) in R, with gull abundance as the response variable, climatic variables (mean, minimum, and maximum air temperature, sea surface temperature) and mean daily fish waste as fixed effects, and study year and collection month as random effects.

To identify factors influencing juvenile proportion, we repeated these analyses models using juvenile proportion as the response variable. Because juvenile gulls first appear in Cordova following fledging from nearby breeding colonies, analyses were restricted to August and September (*n* = 349). Juvenile proportion was highly zero-inflated and assumed only two values (0 or 0.20); therefore, it was analysed as a binary response using Firth’s penalized logistic regression implemented in the *logistf* package (Heinze et al., 2003) in R.

Finally, we examined whether adult abundance was associated with juvenile occurrence to test whether adults facilitated or deterred juvenile use of downtown Cordova. Because this question explicitly concerned seasonal changes in age structure, analyses included the full sampling period (April–September; *n* = 1,414). We fitted a generalized linear mixed-effects model with a binomial error distribution using *lme4*, with juvenile occurrence as the response, adult gull abundance as a fixed effect, and study year and collection month as random effects (Figure S3).

#### Extreme weather events and long-term climate warming

To evaluate the influence of climate change on AIv prevalence, we expanded our analysis to 2011–2020 during the months of June through September. This broader analysis also incorporated observations from sites beyond the immediate vicinity of the fish processors to identify general patterns in AIv prevalence across the Cordova region. The decade-long dataset encompassed the Northeast Pacific marine heatwave (“The Blob”), which persisted from 2014 to 2016 and produced record-high sea surface temperatures (SSTs) (Kintisch, 2015). This climatic anomaly caused widespread ecosystem disruption including mass die-offs and colony failures of seabirds, such as common murres, *Uria aalge* (Piatt et al., 2020; Schoen et al., 2024), and Caspian Terns, *Hydroprogne caspia* (Suzuki et al., 2019). Inclusion of The Blob provided a natural experiment for evaluating how an extreme climatic event influenced AIv prevalence or gull population dynamics.

For each month and year, we calculated AIv prevalence, total fish waste discharged, mean daily air temperature, and SST anomaly. Because systematic gull abundance surveys began in 2016, mean adult abundance and juvenile proportion were available only for 2016–2020. Monthly SST anomalies were calculated following Suzuki et al. (2019). Briefly, a 40-year climatological mean (1965–2005) was calculated for each month and compared with the corresponding monthly SST during the study period. Anomalies were defined as the difference between observed and long-term monthly mean SST, with positive values indicating warmer-than-average conditions and negative values indicating cooler-than-average conditions.

To evaluate long-term relationships among climatic, anthropogenic, and host variables, in R we fitted a generalized additive model (GAM) with restricted knots (k=3) to prevent overfitting, with AIv prevalence as the response variable, SST anomaly, mean daily air temperature, mean gull abundance, juvenile proportion, and mean daily fish waste as fixed effects, and month and year as random effects. To ensure the assumption of independent residuals was satisfied, we tested for correlation between air and SST residuals using a Durbin-Watson test via the *lmtest* package in R. Finally, to test whether AIv prevalence differed during the marine heatwave, we compared annual prevalence among years (2011–2020) using analysis of variance (ANOVA) implemented in the *car* package in R.

## Results

### AIv prevalence peaked in late summer and varied among years

From 2011 to 2020, AIv prevalence typically peaked during the middle of August through the end of September (Figure 2a), though there was inter-annual variation in the seasonal prevalence pattern (Figure 2c). This pattern follows the seasonal trend in August-September when overall gull counts decrease and juvenile proportion increases (Figure S4). Across 10 years, the mean annual AIv prevalence was 5.06% (SE 0.22%), with the lowest prevalence of 3.15% observed in 2017 and the highest prevalence of 8.00% observed in 2020 (Figure 2d).

**Figure 2.**
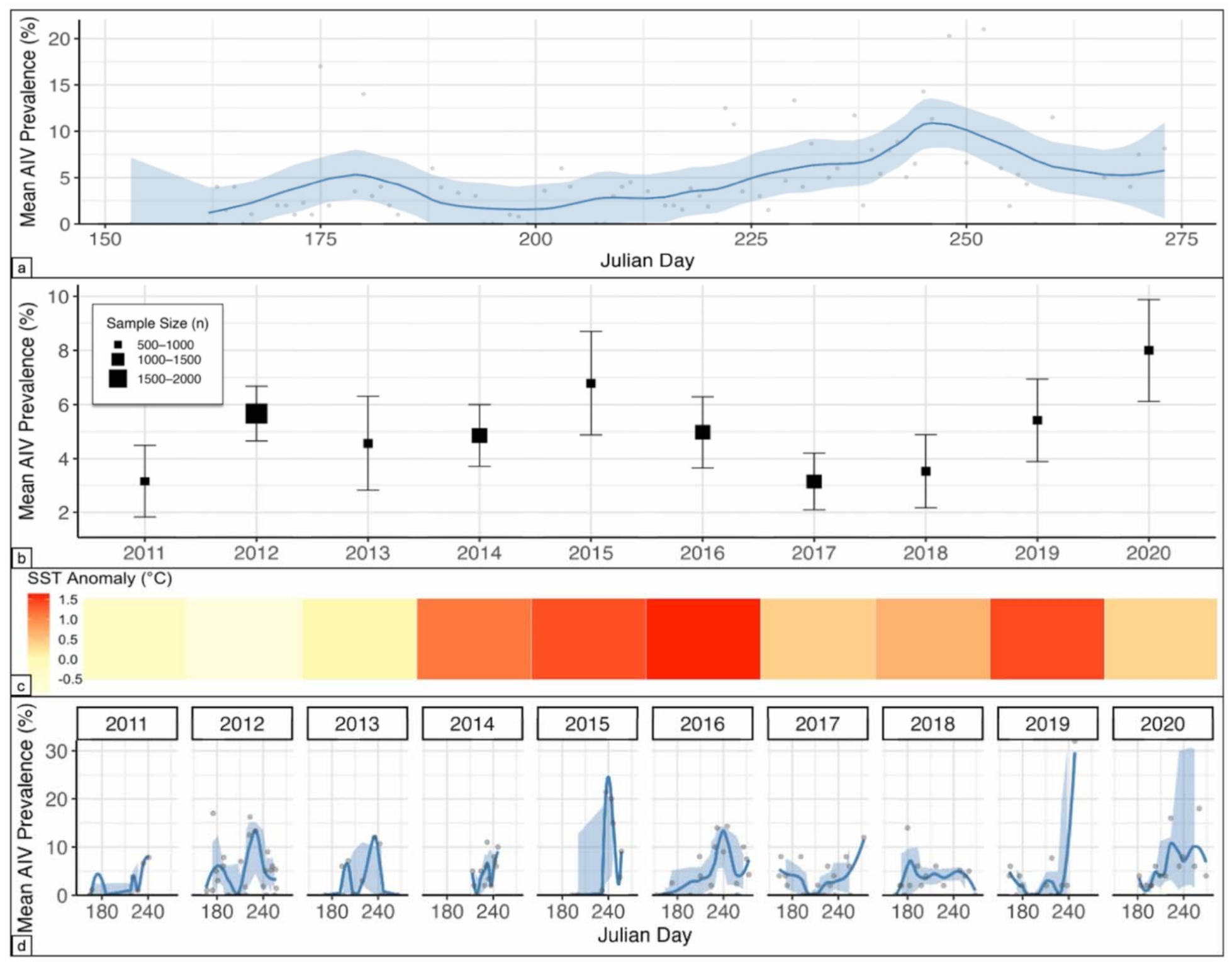
Long-term AIv trends in Cordova from 2011-2020, encompassing The Blob during 2014-2016: (a) mean AIv prevalence per Julian Day across all years with 95% CI, (b) mean annual AIv prevalence with 95% CI, and (c) an annual SST anomaly heat map with corresponding (d) AIv prevalence per Julian Day for each year with 95% CI. Trend lines in panels a) and d) created using a loess smoother function (Chambers & Hastie, 2017) in R.

### Lagged air temperature and host dynamics, but not fish waste, predicted AIv prevalence

The top performing host model predicting AIv prevalence included concurrent (i.e., day 0) number of gulls and proportion of juveniles as fixed effects and study year as a random effect. Prevalence correlated negatively with gull counts (F = 4.54, df = 2, p = 0.005; Figure 3a) and positively with juvenile proportions (F = 4.04, df = 1, p = 0.03; Figure 3b) over 14%.

**Figure 3.**
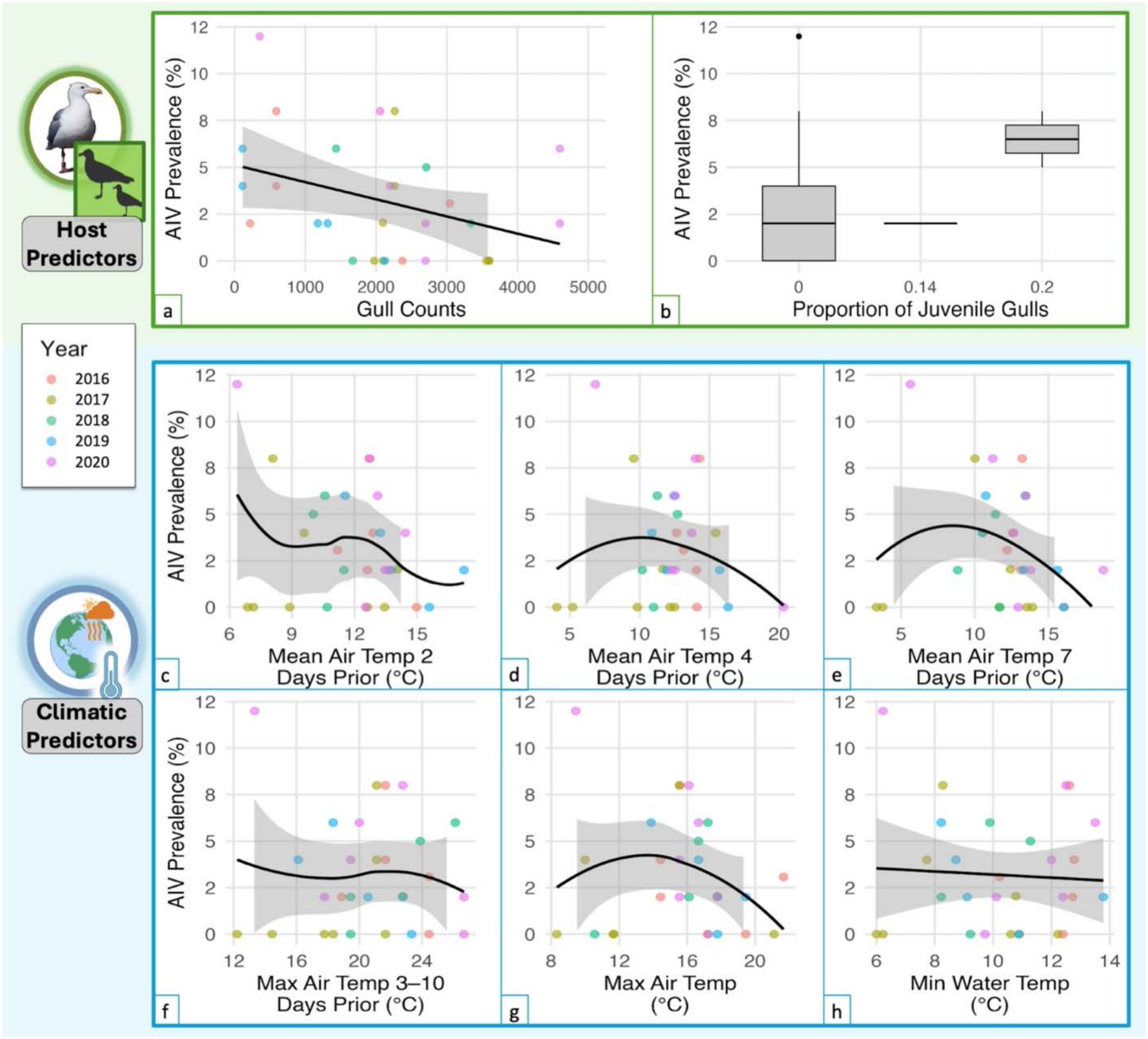
Relationship between AIv prevalence and significant host and climatic predictor variables, including (a) the number of gulls, (b) the proportion of juvenile gulls, mean daily air temperature lagged (c) seven, (d) four, and (e) two days, maximum daily air temperature (f) during the previous 3-to-10-day window and (g) concurrent, and (h) concurrent minimum daily SST.

The top performing climate model predicting AIv prevalence (Figure 4) included study year as a random effect, and fixed effects of mean daily air temperature lagged two, four, and seven days, maximum daily air temperature (both concurrent and during the 3-10 day window), minimum daily air temperature lagged 11 days, and concurrent minimum daily SST. AIv prevalence correlated with mean daily air temperature lagged seven (F = 8.77, df = 2, p <0.001), four (F = 19.87, df = 2, p < 0.001), and two (F = 3.91, df = 1, p = 0.03) days; there appears to be a peak in prevalence at prior mean air temperatures around 10-12°C (Figure 3c, d, e). Prevalence also correlated with maximum daily air temperature, both current (F = 15.85, df = 1, p < 0.001; Figure 3g) and during the previous three-to-10-day window (F = 11.92, df = 2, p < 0.001; Figure 3f), and minimum SST (F = 18.27, df = 2, p < 0.001; Figure 3h). Minimum daily air temperature lagged 11 days did not significantly correlate with prevalence.

**Figure 4.**
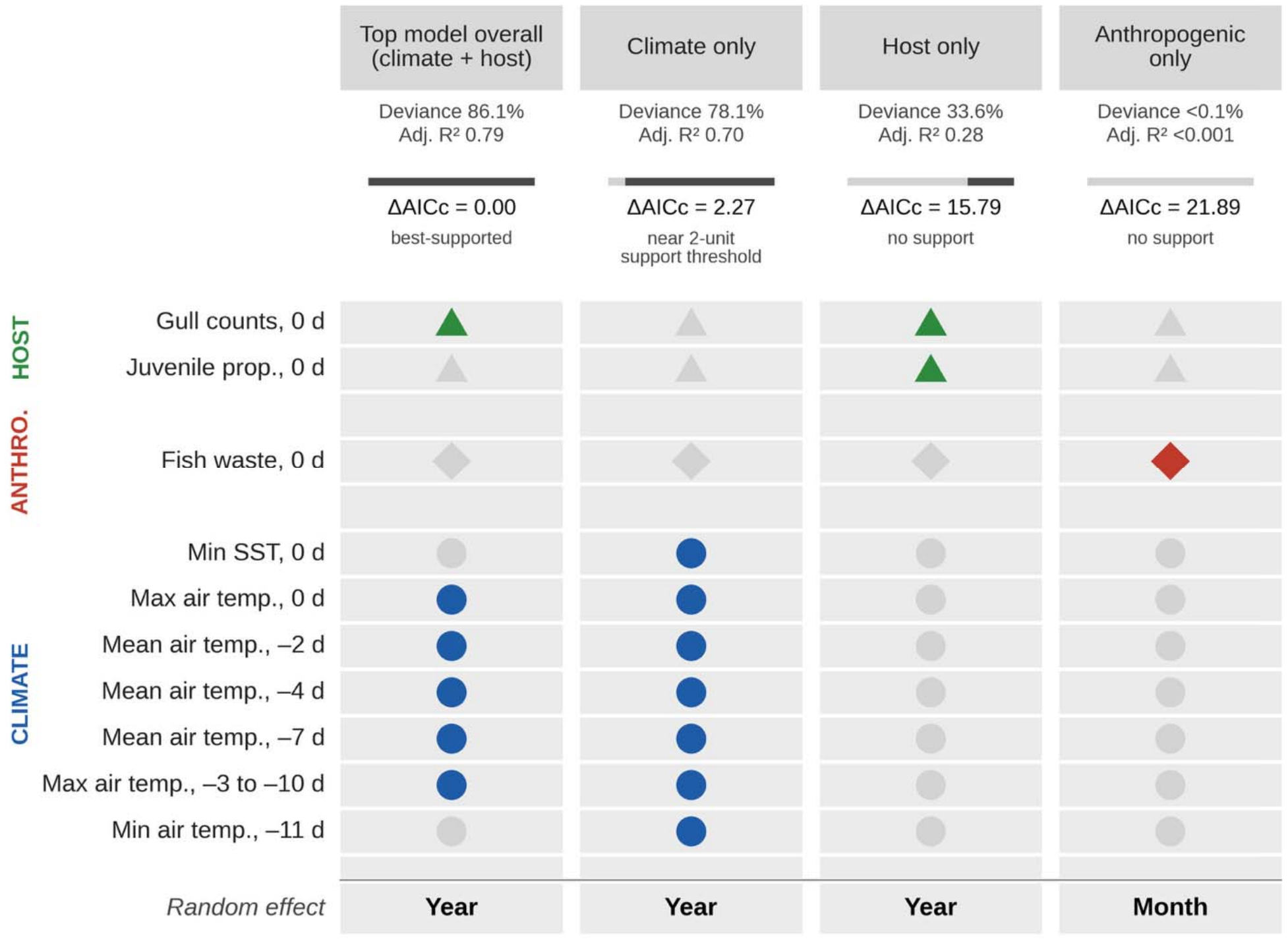
Top models from each grouping of predictor variables ranked by AICc support. Marker color and shape indicate the predictor’s grouping (blue circle = climate, green triangle = host, red diamond = anthropogenic); filled markers show inclusion as a fixed effect in that model, grey markers indicate the variable was not retained. ΔAICc, deviance explained, and adjusted R² are reported per model above the matrix.

The top performing anthropogenic model predicting AIv prevalence (Figure 4) included concurrent mean daily fish waste as a fixed effect and collection month as a random effect. This model did not report any significant effects.

### Air temperature and gull abundance best explained AIv prevalence

Based on the three previous models’ significant findings, the final global model including predictor variables from the climate and host groups of variables, but not the anthropogenic variable group. This final global model included as fixed effects: concurrent gull counts and juvenile proportion, mean daily air temperature lagged two, four, and seven days, maximum daily air temperature (both concurrent and during the 3-10 day window), and concurrent minimum daily SST, along with collection month and study year as random effects (Figure 4) After dredging, the best performing model dropped the random effect of month and the fixed effects of juvenile proportion and concurrent minimum daily SST, meaning the top model overall contained only one host variable (i.e., concurrent gull counts) and five climatic variables, specifically all related to air temperature. All fixed effects in this model significantly correlated with AIv prevalence, showing the same relationships reported by the top climate and host models. Comparison of model performance showed the model that best explained the data (86.1% of data variance) was the one including both host and climatic variables, followed by the model containing only climatic variables, then the top host model, and lastly the top anthropogenic model (Figure 4).

### Climate and fish waste shaped gull abundance and age structure

#### Gull abundance increased with fish waste and varied with air and sea temperature

Gull counts correlated positively with mean (t-value =-13.62, df = 903.07 p < 0.001) and maximum (t-value = 23.79, df = 903.08, p < 0.001) daily air temperatures, and negatively with minimum (t-value = 32.28, df = 903.18, p < 0.001) daily air temperature (see Supplementary Materials, Figure S5a). Gull counts positively correlated with mean (t-value = 15.41, df = 903.17, p < 0.001) and minimum (t-value = −23.53, df = 903.04, p < 0.001) daily SST (Figure S5b). Maximum daily SST did not correlate with gull counts. Gull counts positively correlated with mean daily fish waste (t-value = 8.17, df = 729.91, p < 0.001; Figure S5c).

#### Fewer juveniles when air temperature, fish waste, and gull abundance were high

Juvenile proportion negatively correlated with mean (X^2^ = 5.40, df = 342, p = 0.02; see Supplementary Materials, Figure S6a) and maximum (X^2^ = 20.19, df = 342, p < 0.001; Figure S6b) daily air temperature, mean daily fish waste (z-value = −675.5, df = 345, p < 0.001; Figure S6c), and total gull counts (z-value = −111.2, df = 1,410, p < 0.001; Figure S6d). Furthermore, juveniles were almost exclusively only present (at a proportion of 0.2) when mean air temperatures were around 12°C.

Overall, the results indicate that the system in Cordova facilitates AIv transmission (specifically, increases the probability that a current fecal sample is positive for AIv) when air temperatures the prior week were around 10-12°C and the currently available host population where fecal sampling is occurring consists of lower gull abundance, but with a higher proportion of juveniles (Figure 5).

**Figure 5.**
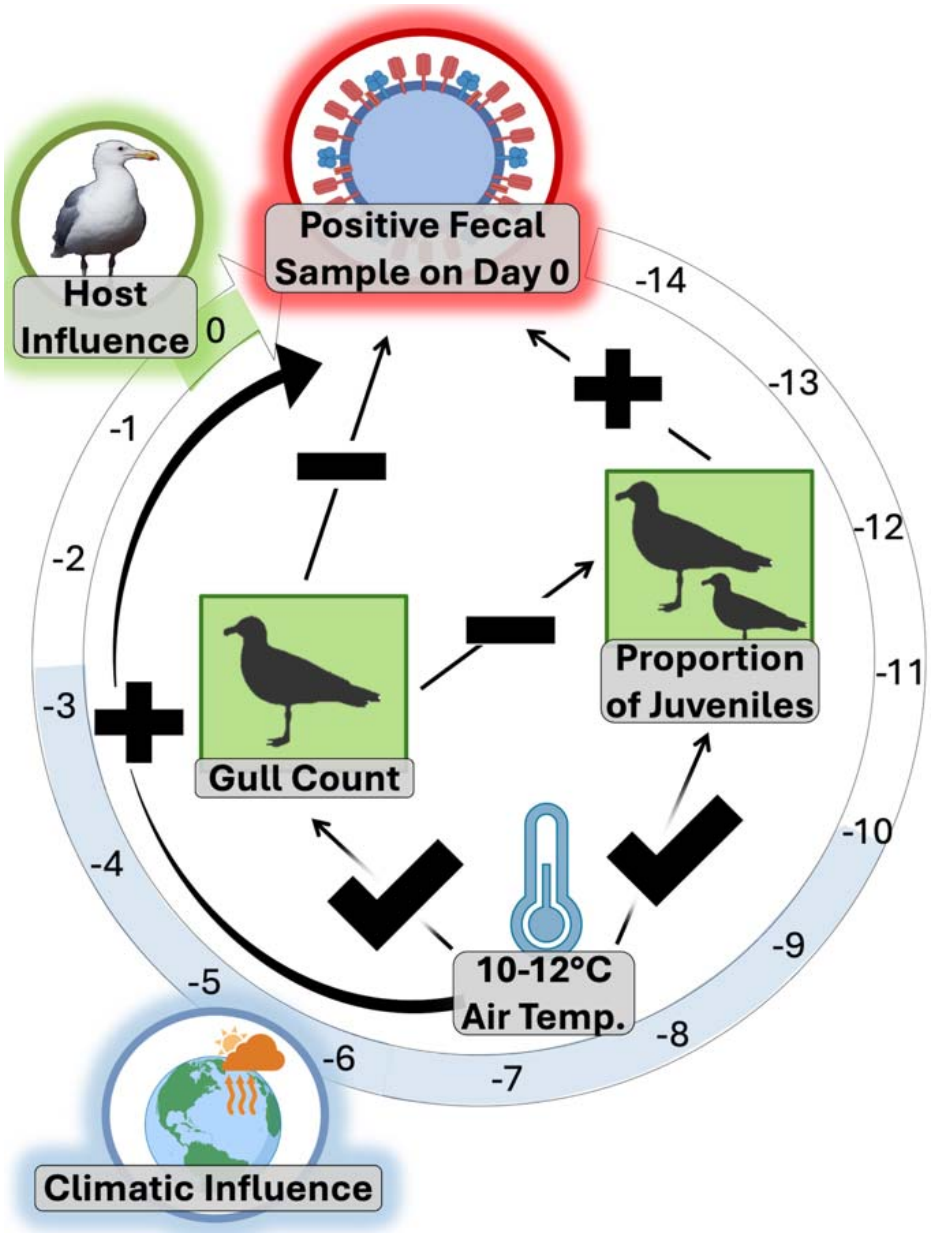
Summary of interactions within the AIv system, temporally lagged up to 14 days prior to a positive fecal sample collection. The figure depicts significant relationships (at α = 0.05) between time-lagged climatic, and concurrent host dynamic, drivers and AIv prevalence, and significant relationships amongst these predictor variables. The negative or positive symbols denote the correlation’s direction, and the check marks indicate the confirmed presence of total gulls and juvenile gulls during certain climatic conditions, specifically when mean daily air temperatures are around 10-12°C.

### The 2014–2016 marine heatwave did not impact AIv prevalence

The results of our long-term analyses were similar to the patterns we found in our analyses for 2016-2020. Specifically, AIv prevalence correlated positively with juvenile proportions (F = 5.74, df = 1.95, p = 0.02; Figure S7b). There was no effect of gull counts, SST, or fish waste on AIv prevalence. There was also no significant effect of mean daily air temperature on prevalence, potentially because detected deviations in air temperature were minimal at this coarser temporal scale. The Durban-Watson test confirmed no significant residual temporal autocorrelation (DW = 1.78, p = 0.22). The results of the ANOVA testing whether The Blob (Figure 2c) affected annual AIV prevalence between 2011-2020 showed no significant difference between years (Figure 2b), indicating the anomalous SST event did not alter AIv prevalence within the gull colony.

## Discussion

Predicting whether climate change will aggravate, diminish, or have a neutral effect on influenza transmission requires resolving how temperature acts on the virus and its hosts at the same time. Across a decade of surveillance in Cordova, AIv prevalence in Glaucous-winged Gulls was best explained not by climate or host dynamics alone, but by their combination. Prevalence was highest when mean air temperatures during the preceding week were around 10–12°C and when fewer gulls, but a higher proportion of juveniles, were present. Anthropogenic food subsidies had no direct relationship with prevalence, yet fish waste was associated with greater gull abundance, suggesting that human activity acts on transmission through the host population rather than through the virus. In contrast, the 2014–2016 northeast Pacific marine heatwave, an extreme event that disrupted seabird populations across the region, did not alter annual prevalence. Together, these results indicate that short-term weather and host demography, rather than sea surface conditions or extreme marine events, structure influenza dynamics in this urbanized gull population.

The effects of climate on pathogens are rarely instantaneous, and resolving them requires matching the timing of environmental conditions to the timing of infection. Lagged climatic variables were more informative than concurrent conditions: the top model retained mean air temperature lagged 2-7 days and maximum air temperature over the preceding 3–10 days. Conditions over the previous week and a half therefore shaped the probability of detecting AIv in fresh feces. This pattern parallels findings from sea ducks and gulls in coastal Maine, where AIv detection was associated with minimum ocean temperatures of 5–8°C approximately 10–11 days before sampling, while concurrent water temperature had no explanatory power (Hall et al., 2020). A key difference between the two studies is the breadth of the transmission window: our results support an extended window of roughly 10 days, compared with the narrow 1–2 day window observed in Hall et al. (2020). We suggest that this prolonged window reflects transmission on land where virions shed in feces can accumulate on built structures where gulls aggregate. However, the material matters: metal or glass structures have been shown to facilitate persistence of the virus for longer periods than wood or concrete (J. P. Wood et al., 2010). Sea water is a more dynamic substrate in which virions are diluted and dispersed away from their source, compressing the period over which environmental conditions are influential.

Two further results point to land-based transmission and to temperature acting on both virus and host. First, every climatic variable in the top combined model was an air temperature; minimum SST was retained in the climate-only model but dropped from the combined model (Figure 4). Second, the relationship between lagged air temperature and prevalence was non-linear, with prevalence peaking at intermediate temperatures of around 10–12°C rather than increasing steadily as temperatures cooled (Figure 3c–e). Because AIv persists longest in cold water and degrades as temperature rises (Stallknecht et al., 1990), a mechanism based on viral persistence alone would predict the highest prevalence under the coldest conditions. The decline in prevalence below 10°C indicates that persistence is not the only process at work. Temperature also tracks host availability: juveniles were almost exclusively present when mean air temperature was around 12°C, so the peak in prevalence may mark the period when conditions favor virion survival and susceptible hosts are present at the same time. As with the amphibian chytrid fungus, in which contrasting thermal responses of host and pathogen jointly drive disease (Raffel et al., 2013), the net effect of temperature on AIv emerges from its combined action on the virus and its hosts.

Host demography also shaped AIv prevalence. Prevalence was negatively related to total gull counts and positively related to the proportion of juveniles, and the long-term analysis confirmed the positive relationship with juvenile proportion across 2011–2020. Prevalence rose from mid-August through September, when adults depart on autumn migration and newly fledged juveniles arrive in Cordova (Figure S4). Juveniles are immunologically naive and therefore more likely than previously exposed adults to become infected and shed virus (Hinshaw et al., 1980; van Dijk et al., 2013), so a shift in age structure toward juveniles is expected to increase prevalence even as total abundance declines. That prevalence tracked the composition of the host population rather than its size is more consistent with frequency-dependent than density-dependent transmission (Huang et al., 2023). Fish waste was positively associated with gull abundance, and juveniles were less likely to be present when fish waste, gull abundance, and air temperature were high. These associations suggest that fish waste concentrates adults near the processors and that juveniles may use downtown Cordova when competition is reduced. Because the juvenile analysis was restricted to August and September, however, the effects of temperature and season on juvenile occurrence cannot be fully separated.

Climate change acts on wildlife disease through both gradual warming and extreme events, and long-term data are needed to capture the effects of both. The 2014–2016 marine heatwave strongly perturbed the Cordova system. It produced record SST anomalies (Kintisch, 2015; Figure 2c), coincided with a collapse of the pink salmon fishery (ADFG, 2024), and was followed by colony failure on Egg Island, which produced few or no local juveniles and an earlier, larger influx of adult gulls into downtown Cordova in 2016 (M. A. Bishop & A. Schaefer, unpubl. data). Comparable heatwaves caused breeding failure and mass mortality in other seabirds (Piatt et al., 2020; Olin et al., 2024). Despite these disruptions, annual AIv prevalence did not differ among years (Figure 2b). One explanation is that juveniles from colonies unaffected by the heatwave moved into Cordova and maintained a supply of susceptible hosts. Juveniles from Middleton Island, approximately 130 km south-southwest of Cordova, did not experience colony collapse during the heatwave (S. Hatch, pers. comm.) and have been recorded in Cordova (Hatch et al., 2011). If so, the pull of the salmon fishery may draw gulls from across the region that sustains a susceptible host pool even when local recruitment fails.

The Blob was primarily a marine anomaly, whereas prevalence in our system tracked air temperature, which likely explains its limited effect. This is consistent with our 2016-2020 analyses, in which SST minimally altered AIv prevalence while host dynamics, such as the proportion of juveniles, were more influential. Those analyses also showed a strong effect of air temperature that the long-term analyses did not recover, possibly because air temperature acts on prevalence at finer temporal scales: conditions over days to weeks may shape local, short-term prevalence but are lost once the data are aggregated more coarsely. Together, these results identify lagged air temperature as a climatic driver of AIv prevalence while detecting no effect of The Blob. Because air temperature rather than SST was the stronger correlate, future air temperature anomalies could still prove consequential for transmission. Warming may broadly reduce AIv persistence by lowering viral stability in the environment (Teitelbaum et al., 2025b), but in the Cordova system, and in other areas of high human activity, urbanization may rescue the virus by shifting gulls toward land-based behavior and concentrating susceptible hosts where the virus persists.

A shortcoming of this study is the limited temporal resolution of anthropogenic drivers, represented by the reported mean daily fish waste. Fish waste was reported as monthly totals, which we converted to daily averages by dividing by the number of processing days. This approach removes the day-to-day variation in discharge that likely governs gull aggregation, so the lack of a direct relationship between fish waste and prevalence should be interpreted with caution. As there was correlation between fish waste and one component of the AIv transmission system, specifically adult gull counts, further research is warranted to examine the role of human activity in this system using finer resolution fish waste data. Second, fecal samples could not be attributed to individual birds or age classes, so we could not determine whether juveniles shed virus at higher rates than adults. Finally, our analyses are correlational, and the mechanisms we propose, including land-based transmission and temperature-dependent persistence on built surfaces, require experimental confirmation.

We suggest future research to conduct laboratory experiments to determine viral stability across time when air temperature is held at 10-12°C. Studies by Hinshaw demonstrate that LPAIv H3N6 virus remained infectious in fecal material for at least 7 days at 20° and 30 days at 4° (Hinshaw et al., 1980). Testing of HPAIv H5N1 has shown that virions remain infectious in fecal matter for at least 13 days at temperatures between 6.8-7.8 °C (J. P. Wood et al., 2010). Measuring the persistence of the H13 and H16 viruses isolated from Glaucous-winged Gulls at temperatures representative of the Alaskan summer could help explain the relationship between lagged air temperatures and AIv prevalence. If a land-based transmission mechanism is supported, there may be practical outcomes for managers tasked with securing wildlife health during outbreaks. Managers in urban-coastal areas could focus on reducing virions that accumulates on built structures, for example by periodically rinsing docks near fisheries. This type of intervention could be useful for pathogens of public health significance, including HPAIv outbreaks that occur in urban-adapted wildlife.

No previous studies on avian influenza virus have explored the interdependence between climate change and the role of human activity. In this urban gull population, AIv prevalence was shaped by short-term air temperature and host demography and did not change during an extreme marine heatwave. The maintenance of a susceptible host population may not exist without the anthropogenic influence of the salmon fishery. Similarly, the concentration of high densities of hosts at remaining wetlands suitable for waterbirds is now shaping influenza epidemics (Takekawa et al., 2023; Yin et al., 2022) The role of human activity in driving seasonal influenza epidemics has also been observed, whereby climate effects were negligible in cities with high human densities (Dalziel et al., 2018). To improve our efforts to understand and predict outbreaks, understanding whether warming will aggravate or diminish influenza transmission in wild birds will require accounting for time lags, the age structure of host populations, and human activity that concentrates hosts.

## Acknowledgements

We thank Kirsti Jurica, Ann Harding and volunteers for valuable assistance with field work. We thank the city of Cordova for land use permission. This study was supported by a North Pacific Research grant (Project No. 1411) awarded to NH, MB and JR, an NSF RAPID (Award No. 2234970) awarded to NH, and funding from the CEIRR NIAID: HHSN272201400008C (2007-2014); HHSN266200700010C (2014-2021); 75N93021C00014 (2021-2028) awarded to JR.

## Author Contributions

NH, JR, and MB conceived the ideas and designed methodology; MB, AS, WP, and NH collected the data; SH analyzed the data; SH and NH led the writing of the manuscript. All authors contributed critically to the drafts and gave final approval for publication. Our study brings together authors from a number of different geographical locations across the nation, including scientists based in the location where the study was carried out (i.e., Cordova, AK). All authors were engaged early on with the research and study design to ensure that the diverse sets of perspectives they represent was considered from the onset. Whenever relevant, literature published by scientists from the region was cited.

The authors declare no conflicts of interests.

## Open Research Statement

All data and code are provided in supplementary material and will be deposited into an open-access data repository (Dryad) if/when this manuscript is accepted for review.

