## Supplementary materials for "Cooler air, not warmer oceans, predicts avian influenza dynamics in an urban seabird"

Supporting material

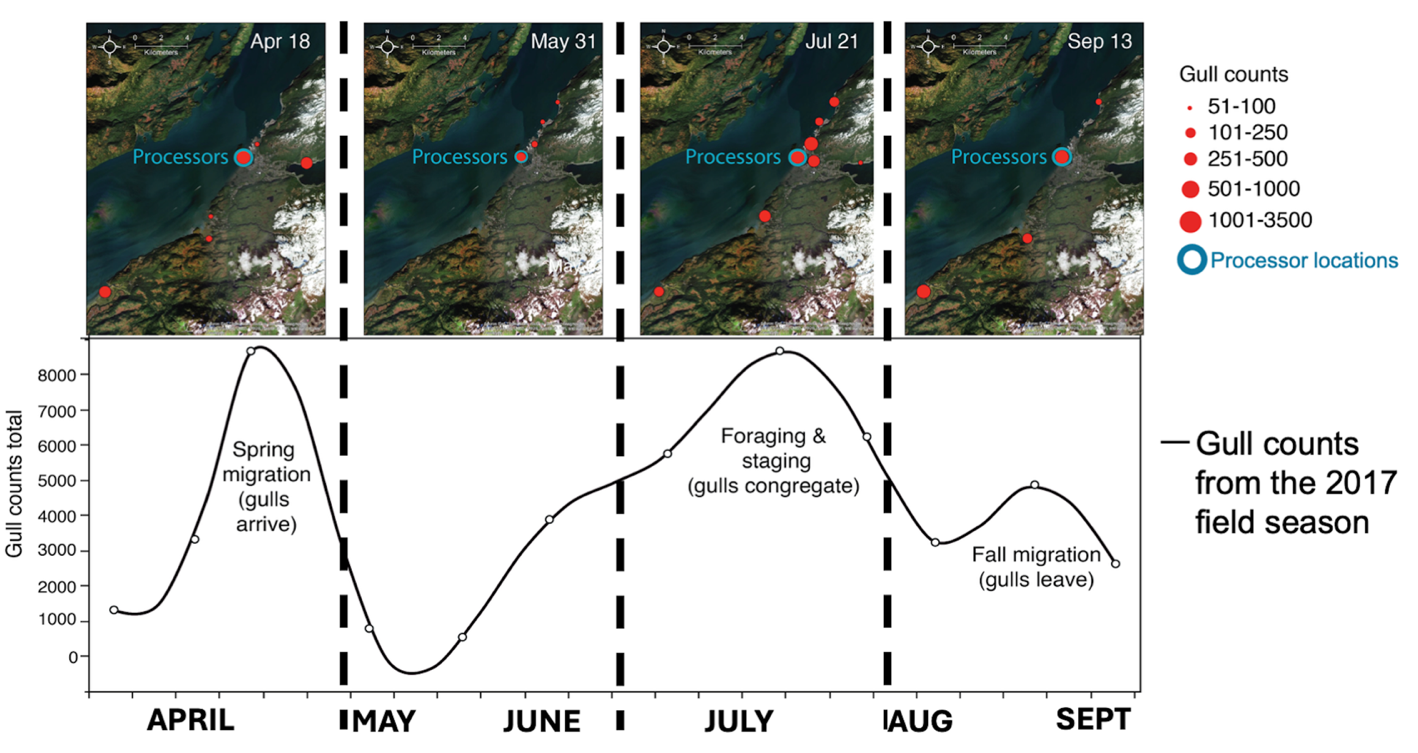

*Figure S1.* Surveys of abundance indicate that the fish processors are the epicenter of gull distribution in Cordova throughout the season (April-September). The peaks in gull abundance reflects the changing demands of migration, breeding and foraging. Data represent gull surveys conducted during 2017.

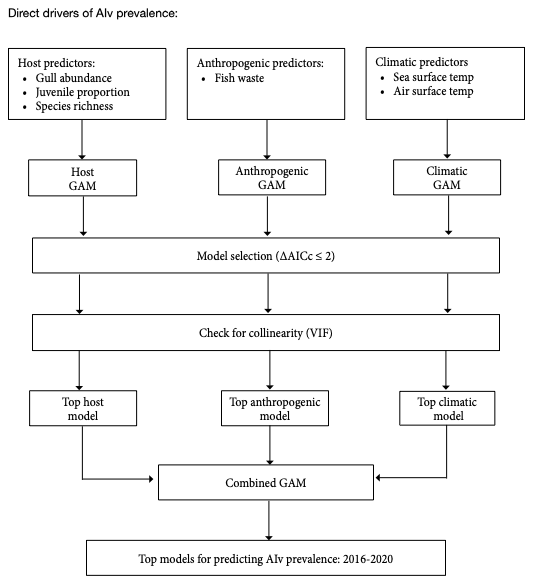
*Figure S2.* This flowchart shows how we modeled the direct host, anthropogenic, and climatic drivers of daily AIv prevalence in gull fecal samples from Cordova Downtown, 2016–2020 (n = 29 sampling days; 1,428 samples). The three boxes at the top list the predictors in each group: host (gull abundance, juvenile proportion, species richness), anthropogenic (fish waste), and climatic (sea surface and air surface temperature). Each group feeds its own GAM (Gaussian distribution, k = 3, with study year and collection month as random effects, response square root-transformed). Arrows from all three GAMs pass through the shared model selection (ΔAICc ≤ 2) and collinearity check (VIF) steps, which produce a top host, top anthropogenic, and top climatic model. These three top models converge into a combined GAM, and the bottom box shows its result: the top models for predicting AIv prevalence.

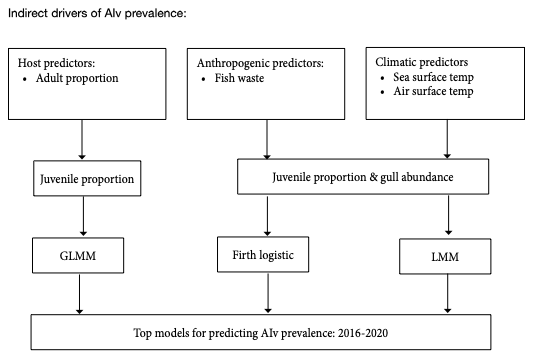

*Figure S3.* This flowchart shows how we tested for indirect drivers of AIv prevalence at Cordova Downtown, 2016–2020. The top boxes list the host (adult proportion), anthropogenic (fish waste), and climatic (sea and air surface temperature) predictors. Arrows link each group to the host traits it was tested against: juvenile proportion for the host predictor, and juvenile proportion and gull abundance for the anthropogenic and climatic predictors. Each pathway used a different model: a GLMM for host, Firth logistic regression for anthropogenic, and an LMM for climatic predictors. All three models feed into the bottom box, the top models for predicting AIv prevalence.

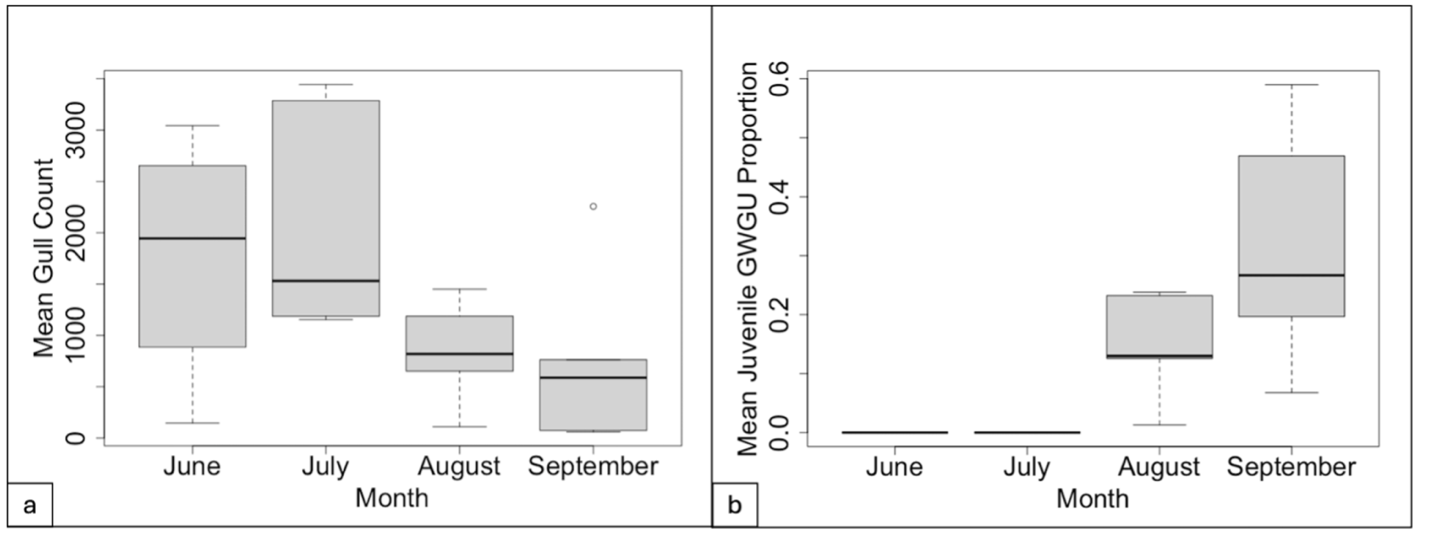

*Figure S4*. Long-term seasonal trends in (a) gull counts and (b) juvenile proportions from 2011 – 2020.

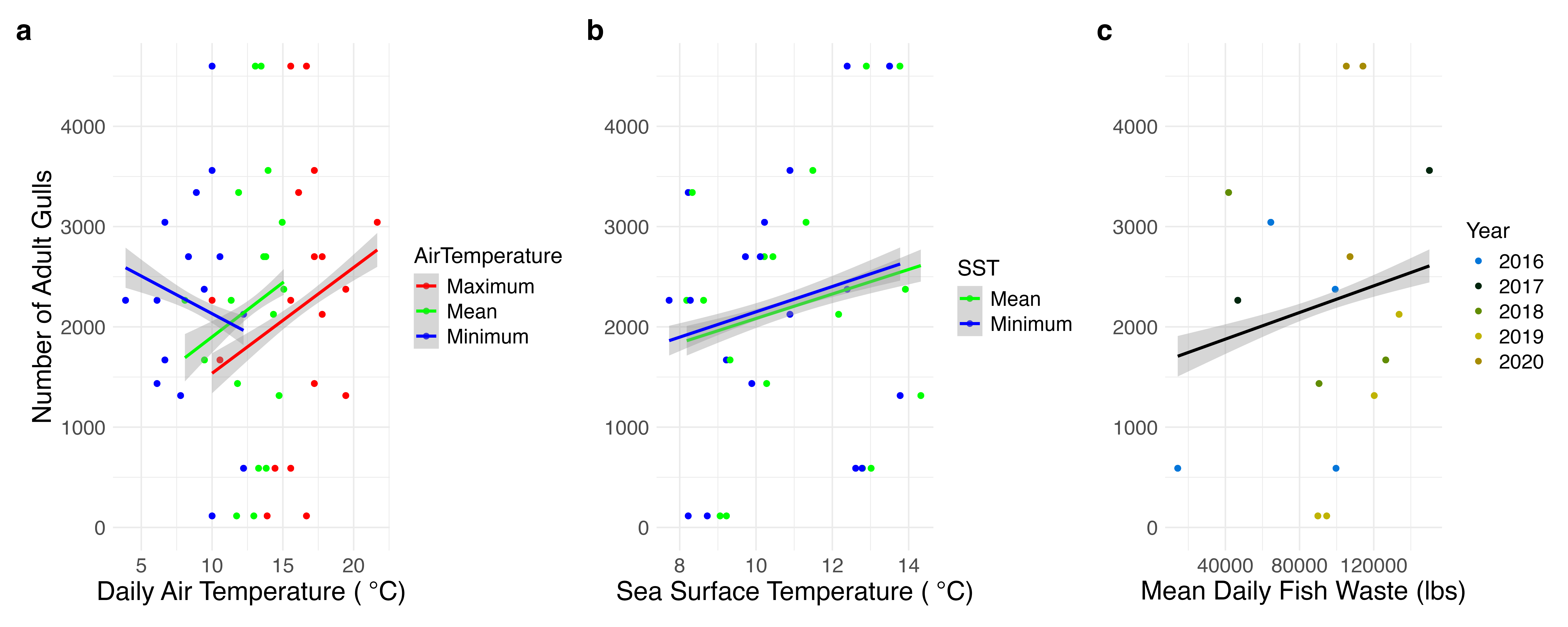

*Figure S5.* Climatic and anthropogenic predictors of adult gull counts, including daily (a) air and (b) sea surface temperatures and (c) fish waste.

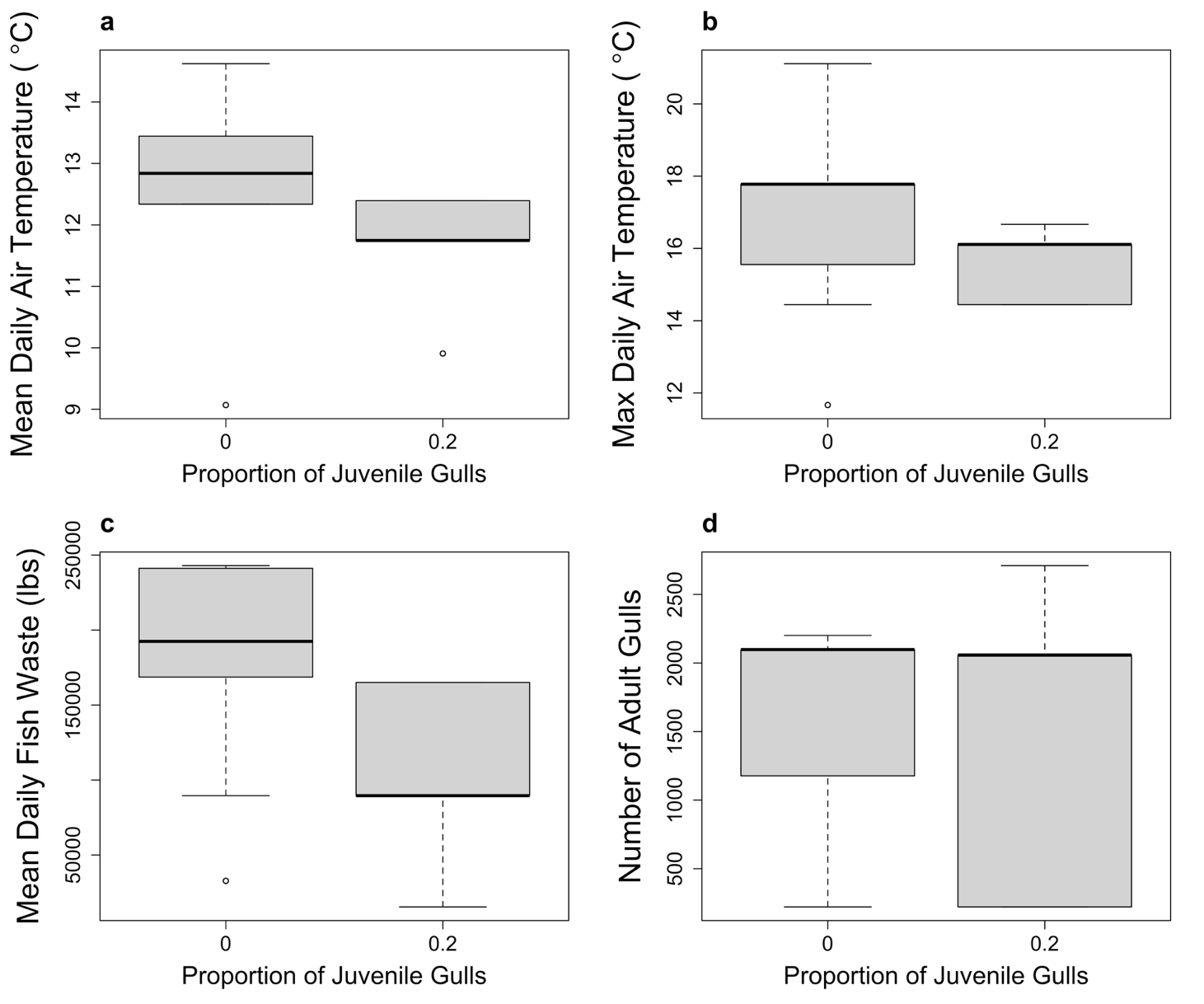

*Figure S6.* Climatic, anthropogenic, and host colony dynamic predictors of juvenile gull proportions, including daily (a) mean and (b) maximum air temperatures, (c) mean daily fish waste, and (d) number of gulls.

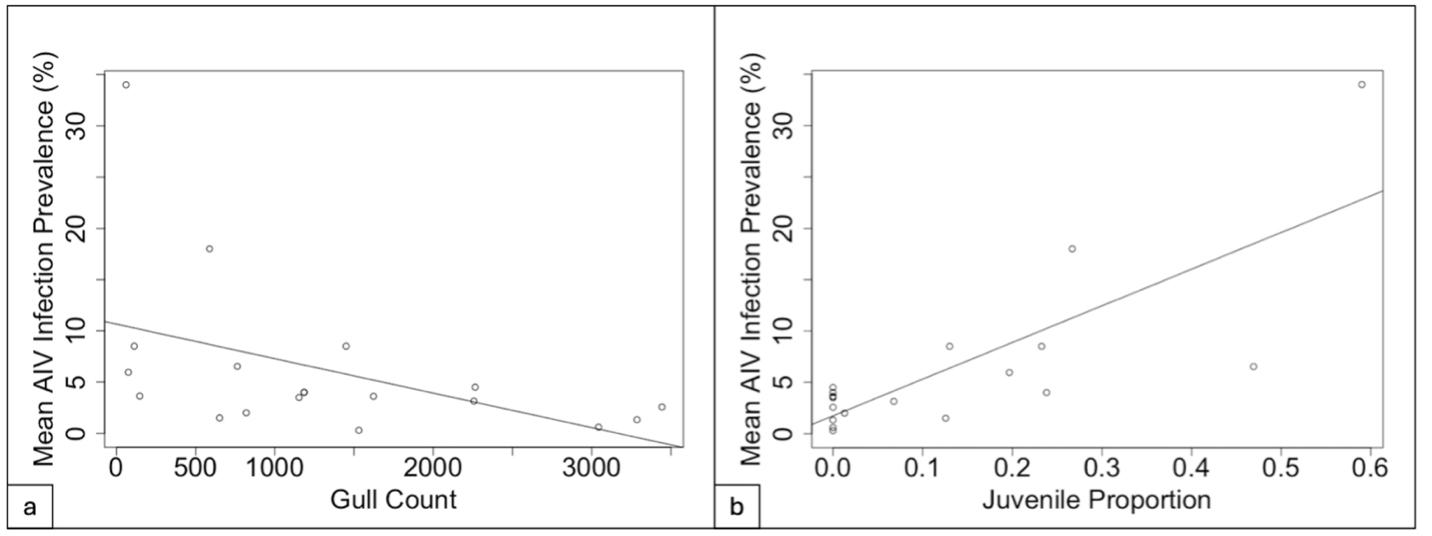

*Figure S7*. AIv infection prevalence in Glaucous-winged Gulls from 2011-2020 versus (a) gull counts and (b) juvenile proportions.

| **Time Lag (Day)** | **Climatic Variables** | | | | | | **Host Variables** | | | | | **Anthropogenic Variables** |
| --- | --- | --- | --- | --- | --- | --- | --- | --- | --- | --- | --- | --- |
|  | *Air Temperature (Daily)* | | | *Sea Surface Temperature (Daily)* | | |  |  |  |  |  |  |
| 0 | Mean (lag 0) | Minimum (lag 0) | Maximum (lag 0) | Mean (lag 0) | Minimum (lag 0) | Maximum (lag 0) | Number of Gulls (lag 0) | Juveniles Present (lag 0) | Juvenile Proportion (lag 0) | Multiple Species Present (lag 0) | Number of Species (lag 0) | Mean Daily Fish Waste (lag 0) |
| 1 | Mean (lag 1) | Minimum (lag 1) | Maximum (lag 1) | Mean (lag 1) | Minimum (lag 1) | Maximum (lag 1) | Number of Gulls (lag 1) | Juveniles Present (lag 1) | Juvenile Proportion (lag 1) | Multiple Species Present (lag 1) | Number of Species (lag 1) | Mean Daily Fish Waste (lag 1) |
| 2 | Mean (lag 2) | Minimum (lag 2) | Maximum (lag 2) | Mean (lag 2) | Minimum (lag 2) | Maximum (lag 2) | Number of Gulls (lag 2) | Juveniles Present (lag 2) | Juvenile Proportion (lag 2) | Multiple Species Present (lag 2) | Number of Species (lag 2) | Mean Daily Fish Waste (lag 2) |
| 3 | Mean (lag 3) | Minimum (lag 3) | Maximum (lag 3) | Mean (lag 3) | Minimum (lag 3) | Maximum (lag 3) | Number of Gulls (lag 3) | Juveniles Present (lag 3) | Juvenile Proportion (lag 3) | Multiple Species Present (lag 3) | Number of Species (lag 3) | Mean Daily Fish Waste (lag 3) |
| 4 | Mean (lag 4) | Minimum (lag 4) | Maximum (lag 4) | Mean (lag 4) | Minimum (lag 4) | Maximum (lag 4) | Number of Gulls (lag 4) | Juveniles Present (lag 4) | Juvenile Proportion (lag 4) | Multiple Species Present (lag 4) | Number of Species (lag 4) | Mean Daily Fish Waste (lag 4) |
| 5 | Mean (lag 5) | Minimum (lag 5) | Maximum (lag 5) | Mean (lag 5) | Minimum (lag 5) | Maximum (lag 5) | Number of Gulls (lag 5) | Juveniles Present (lag 5) | Juvenile Proportion (lag 5) | Multiple Species Present (lag 5) | Number of Species (lag 5) | Mean Daily Fish Waste (lag 5) |
| 6 | Mean (lag 6) | Minimum (lag 6) | Maximum (lag 6) | Mean (lag 6) | Minimum (lag 6) | Maximum (lag 6) | Number of Gulls (lag 6) | Juveniles Present (lag 6) | Juvenile Proportion (lag 6) | Multiple Species Present (lag 6) | Number of Species (lag 6) | Mean Daily Fish Waste (lag 6) |
| 7 | Mean (lag 7) | Minimum (lag 7) | Maximum (lag 7) | Mean (lag 7) | Minimum (lag 7) | Maximum (lag 7) | Number of Gulls (lag 7) | Juveniles Present (lag 7) | Juvenile Proportion (lag 7) | Multiple Species Present (lag 7) | Number of Species (lag 7) | Mean Daily Fish Waste (lag 7) |
| 8 | Mean (lag 8) | Minimum (lag 8) | Maximum (lag 8) | Mean (lag 8) | Minimum (lag 8) | Maximum (lag 8) | Number of Gulls (lag 8) | Juveniles Present (lag 8) | Juvenile Proportion (lag 8) | Multiple Species Present (lag 8) | Number of Species (lag 8) | Mean Daily Fish Waste (lag 8) |
| 9 | Mean (lag 9) | Minimum (lag 9) | Maximum (lag 9) | Mean (lag 9) | Minimum (lag 9) | Maximum (lag 9) | Number of Gulls (lag 9) | Juveniles Present (lag 9) | Juvenile Proportion (lag 9) | Multiple Species Present (lag 9) | Number of Species (lag 9) | Mean Daily Fish Waste (lag 9) |
| 10 | Mean (lag 10) | Minimum (lag 10) | Maximum (lag 10) | Mean (lag 10) | Minimum (lag 10) | Maximum (lag 10) | Number of Gulls (lag 10) | Juveniles Present (lag 10) | Juvenile Proportion (lag 10) | Multiple Species Present (lag 10) | Number of Species (lag 10) | Mean Daily Fish Waste (lag 10) |
| 11 | Mean (lag 11) | Minimum (lag 11) | Maximum (lag 11) | Mean (lag 11) | Minimum (lag 11) | Maximum (lag 11) | Number of Gulls (lag 11) | Juveniles Present (lag 11) | Juvenile Proportion (lag 11) | Multiple Species Present (lag 11) | Number of Species (lag 11) | Mean Daily Fish Waste (lag 11) |
| 12 | Mean (lag 12) | Minimum (lag 12) | Maximum (lag 12) | Mean (lag 12) | Minimum (lag 12) | Maximum (lag 12) | Number of Gulls (lag 12) | Juveniles Present (lag 12) | Juvenile Proportion (lag 12) | Multiple Species Present (lag12) | Number of Species (lag 12) | Mean Daily Fish Waste (lag 12) |
| 13 | Mean (lag 13) | Minimum (lag 13) | Maximum (lag 13) | Mean (lag 13) | Minimum (lag 13) | Maximum (lag 13) | Number of Gulls (lag 13) | Juveniles Present (lag 13) | Juvenile Proportion (lag 13) | Multiple Species Present (lag 13) | Number of Species (lag 13) | Mean Daily Fish Waste (lag 13) |
| 14 | Mean (lag 14) | Minimum (lag 14) | Maximum (lag 14) | Mean (lag 14) | Minimum (lag 14) | Maximum (lag 14) | Number of Gulls (lag 14) | Juveniles Present (lag 14) | Juvenile Proportion (lag 14) | Multiple Species Present (lag 14) | Number of Species (lag 14) | Mean Daily Fish Waste (lag 14) |
| Lagged Window: 0-7 | Mean (0-7) | Minimum (0-7) | Maximum (0-7) | Mean (0-7 | Minimum (0-7) | Maximum (0-7) |  | | | | | |
| Lagged Window: 3-10 | Mean (3-10) | Minimum (3-10) | Maximum (3-10) | Mean (3-10 | Minimum (3-10) | Maximum (3-10 |  |  |  |  |  |  |
| Lagged Window: 7-14 | Mean (7-14) | Minimum (7-14) | Maximum (7-14 | Mean (7-14) | Minimum (7-14) | Maximum (7-14) |  |  |  |  |  |  |

**Table S1. List of all predictor variables, organized by group (climate, host, or anthropogenic), included in global models.** We investigated six climatic variables (three air and three sea surface temperatures) all lagged from day 0 (i.e., day of fecal sample collection) to 14 days prior and lagged during seven-day windows of 0-7, 3-10, and 7-14 days. We also investigated five host variables and one anthropogenic variable, all lagged 0 to 14 days. In total, we investigated 186 predictor variables.
